# Ensemble Boolean network of floral sex determination: attractor basins predict a graded DELLA gate in *Trichosanthes kirilowii*

**DOI:** 10.64898/2026.11.30.770111

**Authors:** Xiaoyun Guo, Fengbei Fu, Ben Qin, Jing Wang, Min Ou, Ying Hu, Zhu Qiao

**Author notes:** Correspondence: Zhu Qiao, and Ying Hu. These authors contributed equally to this work (Xiaoyun Guo, Fengbei Fu).

## Abstract

How a floral primordium commits to one sex while morphologically ambiguous remains unresolved; most models invoke a master regulator. We combined stage-resolved transcriptomics of male and female buds of an octoploid cucurbit Trichosanthes kirilowii with co-expression analysis and Boolean network modeling. The sexes were transcriptionally distinct at the earliest stage. Nineteen of 49 B- and C-class organ-identity genes were sex-biased, with a between-sex distance 3.3-fold larger than the replicate distance. GENIE3 reduced 514 transcription factors to six candidates, three sequence-specific (DELLA/GAIP-B, ATHB-6, bHLH149). Coarse-graining them into a ten-node Boolean network gave three to eight attractors, with an uncommitted state the largest basin in all eleven networks and the female-like basin 9.4–28.1%. Clamping DELLA ON never reduced the female-like basin, nor did clamping it OFF increase it, but the effect ranged from none to complete collapse. DELLA therefore sets the probability of the female state rather than determining it. In the field, feminized flowers grew adjacent to normal male flowers on one shoot; their bulk transcriptome stayed male-like and DELLA did not move, while carpel-identity markers rose by 9.5–13.7 log2 units. Morphology can change while the decision layer does not: what a probability-setting gate predicts but a master switch does not.

## Introduction

Dioecy, the separation of male and female function onto different individuals, has evolved independently for more than 100 times across angiosperms (Barrett, 2002; Renner, 2014). In dioecious plants, floral primordia initiate as structures that are morphologically indistinguishable between two sexes (Tanurdzic & Banks, 2004), and sexual fate is subsequently resolved by the selective arrest of either stamens or carpels (Bai et al., 2004; Diggle et al., 2011). This window, in which buds are morphologically ambiguous although their molecular fates may already have diverged, sits between developmental biology and evolutionary genetics. It raises the question this paper addresses: how does a gene regulatory network commit to a fate, and how does that logic reach the macroscopic outcomes, such as sex ratio?

The Cucurbitaceae have long served as a paradigm for plant sex determination. Over the past two decades, molecular genetic studies in cucumber (*Cucumis sativus*) and melon (*Cucumis melo*) have established a linear, ethylene-centered pathway (Boualem et al., 2008, 2015; Martin et al., 2009; Zhang et al., 2017; Zhang H et al., 2021). Its core consists of the ethylene biosynthesis genes *ACS11* and *ACS7* and the zinc-finger transcription factor *WIP1*: ethylene synthesized by ACS11 suppresses WIP1, relieving WIP1-mediated repression of the carpel identity gene *CRC* and permitting female development. More recently the auxin response factor *CsARF3* was identified as a node linking auxin and ethylene signalling to femaleness (Han et al., 2026). The cucurbit system is now among the most mechanistically resolved models of plant sex determination.

That paradigm is now reaching its explanatory limit. It predicts that perturbing a key node should give clean, binary sex reversals, yet the phenotypes observed are usually partial. TILLING mutants of *CmWIP1* produce incomplete rather than complete reversals (Zhang et al., 2022). The *F* locus is incompletely dominant, and field-grown cucumbers respond to temperature and photoperiod (Lai et al., 2018; Ma et al., 2022). Mechanisms also differ among cucurbit lineages, and the ACS11–WIP1 axis cannot be extrapolated to all genera such as *Trichosanthes* (Hu et al., 2020; Ma et al., 2022). In *T. kirilowii*, transcriptome screens have catalogued candidates without assigning any of them a causal role: eleven genes from GO/KEGG enrichment and qRT-PCR (Hu et al., 2020), the ERF family (Song et al., 2026), and 80 sex-biased miRNAs (Hu et al., 2023). Bud sex differentiation has been described anatomically in the same species (Xin et al., 2018), but no study has moved from these catalogues to a dynamical model. In the congener *T. pilosa*, sex-biased genes are roughly fifteen-fold more numerous in buds than in open flowers (Zhao et al., 2024). These observations suggest something more general. Sexual fate may not follow from the binary state of a single switch; it may emerge from how the whole network behaves near a threshold. This aligns with arguments in animal systems that the master sex determiner concept is an inaccurate description of developmental regulation, and that continuous genetic variation is converted into discrete phenotypes at thresholds (Kocher et al., 2024).

Waddington (1957) depicted development as an epigenetic landscape in which the depth and bifurcation of valleys determine developmental stability, and Kauffman (1969) formalized it with Boolean networks, showing that the state space converges to a finite number of attractors whose basin sizes quantify the system’s preference for each fate. Boolean models of floral organ identity were among the first to apply this apparatus to plants, showing that a small set of logical rules reproduces the stable states seen in mutants (Mendoza & Alvarez-Buylla, 1998; Espinosa-Soto et al., 2004). The same approach has since been used to ask how stable states emerge from noisy regulatory interactions (Álvarez-Buylla et al., 2016). Two lessons carry over. A network can have more than one stable state, and which one a cell can reach depends on its startup configuration rather than on the strength of any single input; and the informative predictions of such a model are qualitative (which states exist, how large their basins are, how they respond to perturbation) rather than quantitative. A master regulator is then not the sole determinant but a modifier of the probability of crossing a threshold, and both lessons are testable with the data available here.

Extending this logic to plant sex determination yields three testable predictions. (i) Transcriptional divergence should be detectable before morphological resolvable differentiation. (ii) candidate threshold-setting nodes should be identifiable by network analysis and validated by perturbation of the inferred network rather than by centrality rank; and (iii) the intrinsic asymmetry of attractor basins should generate a testable expectation about the probability of the two sexual outcomes, which is a different claim from a prediction of population sex ratio. Polyploidy makes the framework particularly relevant, because duplicated genomes distribute dosage across homeologs and convert a discrete switch into a graded threshold (Comai, 2005; Birchler & Veitia, 2012; Van de Peer et al., 2017). Here we test these predictions in the polyploid dioecious cucurbit *Trichosanthes kirilowii*. Figure 8 sets out four portable steps: screen a co-expression network, coarse-grain the candidates into a Boolean model, stress-test its claims, and validate externally. We integrate stage-resolved transcriptomics with co-expression network modeling, a topology screen and Boolean dynamic simulations. The study also includes an unplanned natural test. Male plants of this species occasionally produce flowers with a female-like morphology under field conditions, without any experimental intervention; such a variant allows us to ask directly whether morphology can change while the decision layer remains unchanged. We ask (1) at which developmental stage the floral transcriptome diverges before morphology resolves; (2) which candidate nodes bridge early and late programs, and whether functional perturbation supports a threshold-setting role; and (3) whether the resulting attractor landscape provides a computable account of sex-ratio bias. Throughout we separate what the data support from what they merely suggest: topology is used as a screening step only, and we report the network analyses that failed to reproduce.

## Materials and methods

### Plant material and sequencing

Individuals of *Trichosanthes kirilowii* cv. Wanlou 20 (皖蒌 20 号), released by the Anhui Academy of Agricultural Sciences, were grown under field conditions at the Guangxi Botanical Garden of Medicinal Plants, Nanning, China (108.38° E, 22.86° N). Cultivation was open-field and environmentally uncontrolled: temperature, photoperiod and precipitation followed ambient conditions, and no glasshouse or climate-chamber treatment was applied. *T. kirilowii* comprises both diploid (2n = 22) and octoploid (2n = 88) cytotypes in Chinese cultivation (Qian et al., 2012). The material used here was octoploid, 2n = 8x = 88, so each locus may be represented by up to eight homeologs.

Male and female floral buds were collected from six developmental stages (M01– M06 and F01–F06) with three biological replicates for each stage, giving 36 staged libraries (Figure 1). Two pooled groups of three libraries each were added. The first, referred to throughout as pool B, comprised female-like flowers that appeared spontaneously on male plants under field conditions. No treatment of any kind was applied to these plants, and the conversion therefore arose from endogenous or environmental causes that were neither imposed nor controlled in this study. The converted and normal flowers were borne on the same shoot at adjacent nodes, which rules out a local application: any treatment able to convert one flower would have reached its neighbour. The second (M_pool) was a pool of normal male flowers collected from the same field and served as the control. Each pool was sequenced in triplicate. Buds were staged by a single observer on the basis of bud length and anther/stigma development; at the earliest stage the two sexes were not separable by eye at this resolution.

**Figure 1.**
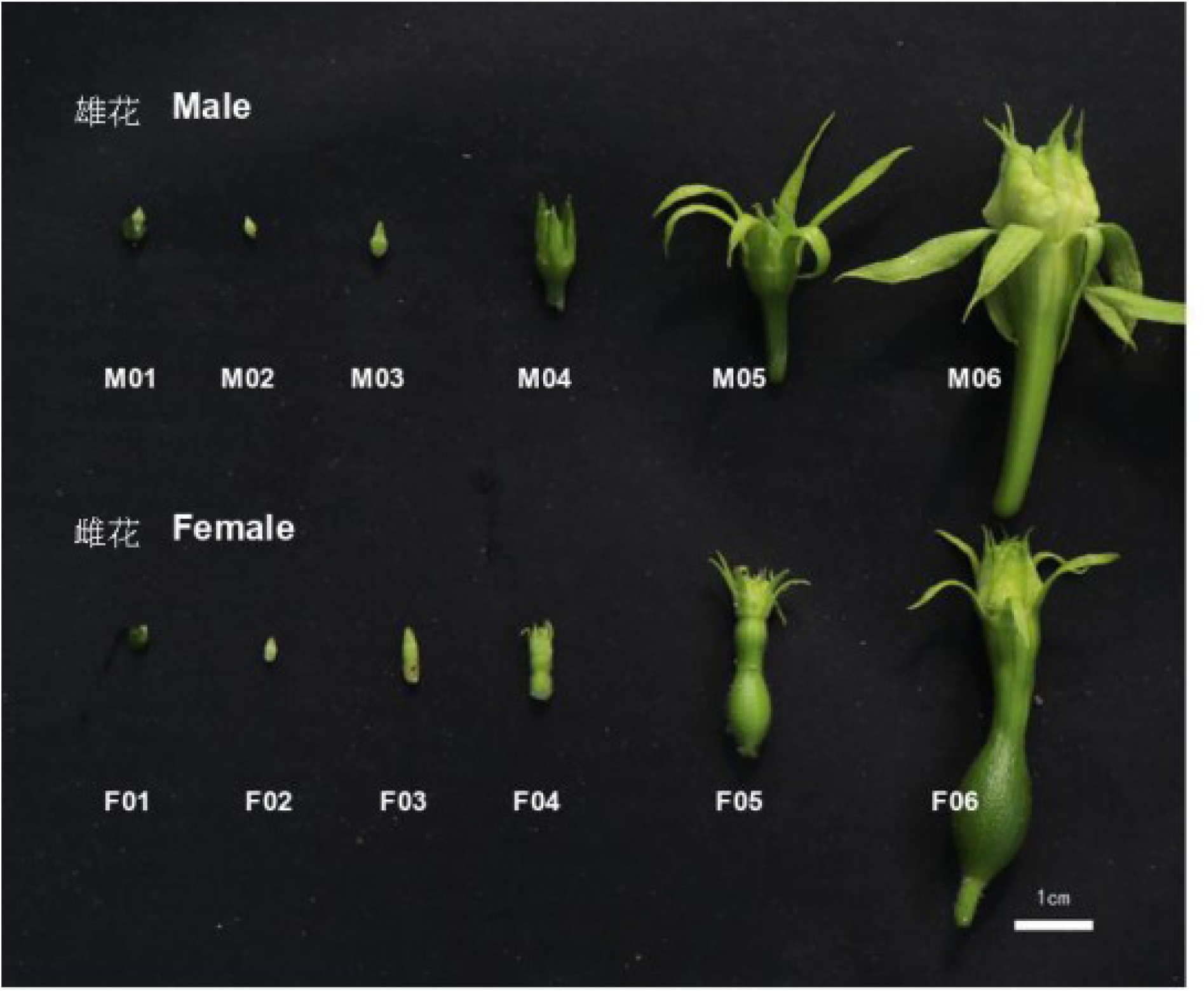
Floral buds of *Trichosanthes kirilowii* at the six developmental stages sampled, labeled M01-M06 (male, top) and F01-F06 (female, bottom); 1 cm scale bar. At stages 1-3 the sexes cannot be separated by eye at this resolution, which is the morphological criterion used for staging.

Total RNA was extracted and checked for purity, concentration and integrity. Library preparation, sequencing, transcriptome assembly, annotation and read counting were carried out by Biomarker Technologies (Beijing, China). Full-length cDNA was synthesized with the SMARTer PCR cDNA Synthesis Kit, then amplified, end-repaired, ligated to SMRTbell adapters and digested with exonuclease. Two SMRT cells were sequenced on the PacBio platform. For the 42 short-read libraries, mRNA was enriched on oligo(dT) beads, fragmented, reverse-transcribed with random hexamers, end-repaired, A-tailed, adapter-ligated, size-selected on AMPure XP beads and PCR-amplified. Raw reads were trimmed of adapters and primers and filtered for low-quality bases.

### Assembly, annotation and quantification

Assembly, annotation and read counting were performed by Biomarker Technologies, and the assembled transcript sequences, their annotation and the resulting count matrix were used unchanged in every analysis reported here. The pipeline was as follows. Two Iso-Seq libraries were prepared, one from pooled female buds and the other from pooled male buds, each combining the six stages within a sex; these were distinct from the B and M_pool groups sequenced on the short-read platform. They were processed through the standard Iso-Seq workflow: circular consensus sequences were generated, classified as full-length or non-full-length and clustered, and low-quality consensus sequences were corrected against the matching Illumina reads with proovread. Iso-Seq high-quality full-length transcripts (Rhoads & Au, 2015) were de-redundified with CD-HIT (Fu et al., 2012) at 99% identity, and transcripts differing only at the 5’ end were merged after GMAP alignment using cDNA_Cupcake. The two libraries were combined into a single non-redundant reference. Clean reads were mapped to that reference with HISAT2 (Kim et al., 2019) and counted; FPKM values were supplied by the provider and were not used (see below). Across the 42 libraries, between 77.5% and 84.5% of reads mapped to the reference, of which 35.1-41.9% mapped uniquely and 37.4-45.5% mapped to multiple loci (Table S9b). Multiple mapping was expected against a de novo transcript reference, because isoforms of the same gene shared most of their sequence. Counts were therefore taken over all mapped reads rather than over uniquely mapped reads, as supplied in the provider’s count matrix. The ‘F_’ and ‘M_’ prefixes of transcript identifiers denote the long-read library from which a transcript was assembled and not the sex of the samples in which it is expressed. Counts, not FPKM values, were used for every statistical test, for three reasons that follow from how FPKM was defined. FPKM was normalized to a sample-specific total, and that total was sensitive to composition: when a few transcripts dominated a library, every other transcript’s FPKM shifts with them, which was precisely the situation in a comparison between sexes that differ in a small number of very highly expressed genes. Count models avoided this by estimating a size factor from the bulk of the transcripts (median-of-ratios in DESeq2, TMM in limma-voom) and a per-gene dispersion on the count scale; neither was available once the data have been converted to FPKM. FPKM was also not a variance-stabilizing transformation and therefore unsuitable for the tests used here, whereas the descriptive analyses (PCA, clustering, WGCNA, GENIE3) used the variance-stabilizing transformation of DESeq2, which was designed for that purpose. Finally, for a comparison within a transcript, length normalization cancelled, so FPKM offered no advantage on that axis either.

### Assembly completeness and homeolog resolution

Completeness was assessed with BUSCO v3.0.2 (Simão et al., 2015) in transcriptome mode against embryophyta_odb9, a set of 1,440 single-copy orthologues. The two de-redundified libraries were assessed separately, before merging. The female library was 80.4% complete (42.8% single-copy, 37.6% duplicated, 3.6% fragmented, 16.0% missing) and the male library 76.3% complete (41.6% single-copy, 34.7% duplicated, 4.3% fragmented, 19.4% missing); counts and percentages were given in Table S9a.

Because the reference was a de novo transcriptome rather than a chromosome-scale assembly, homeologous copies were resolved only to the extent that they assemble as distinct transcripts. Three consequences followed, and they bore on every downstream analysis.

### Retention

The duplicated fraction of the BUSCO assessment was the most direct available proxy for homeolog retention. For the duplicated fractions obtained here, 37.6% and 34.7% were well above the few per cent typical of diploid transcriptomes, which was consistent with the retention of homeologous copies. They were, however, well below what eight homeologs per locus would give if all copies were resolved, which indicated that most homeologs either collapsed during assembly or were too similar in sequence to be separated. In transcriptome mode, multiple isoforms of a single gene also inflated this fraction, so the value was an indicator rather than a measurement (Table S9a).

### Collapsing

With homeologs not separated, a single transcript represented the summed expression of two or more homeologs. This inflated the counts of a collapsed locus but did not create spurious sex differences, because the sum was taken over the same homeologs in every sample.

### Consequence for the network analyses

GENIE3 and WGCNA treated each transcript as an independent variable. Homeolog pairs that failed to collapse appeared as near-duplicate nodes with near-identical profiles. This inflated the node count and could have inflated the centrality of highly expressed loci, which was one further reason we treated the topology screen as a filter rather than as a result.

### Quality control and filtering

Note that the F_ and M_ transcript prefixes denoted the library a transcript was assembled from, not the sex in which it was expressed; staged sex is the phenotype recorded at collection and is used for every contrast. Within-group reproducibility was assessed by Spearman correlation of variance-stabilized expression; samples whose mean correlation with their group mates fell below 0.8 were flagged (Figure S16a). Two groups were removed (Figure S16): F02 (transcriptionally male, with all three replicates on the male side of the marker panel; none of 35 strictly female-specific transcripts expressed) and M04 (within-group correlation 0.774; individual replicates 0.72 and 0.796). Low-expression transcripts were removed with ‘edgeR::filterByExpr’ (Robinson et al., 2010; min.count 10, min.prop 0.7, min.total.count 15) applied to the sex × stage grouping, retaining 55,256 transcripts.

### Normalization and differential expression

‘DESeq2::vst’ (Love et al., 2014; blind = TRUE, nsub = 1,000) was used for all descriptive, clustering and network analyses; raw counts were used for testing. Differential expression used DESeq2 (Wald test) on raw counts pre-filtered to counts ≥ 10 in at least three samples, with significance defined as |log₂FC| ≥ 1 and a Benjamini–Hochberg false discovery rate (Benjamini & Hochberg, 1995) below 0.05. As an independent check the stage-1 contrast was re-analyzed with limma-voom (Ritchie et al., 2015) on the same filtered matrix (‘filterByExpr’, TMM normalization, ‘voom’, ‘lmFit’, ‘eBayes’, contrast F1 − M1); 14,203 transcripts were called by both pipelines (Jaccard 0.953, log₂FC *r* = 0.991).

### Stage-1 sexual maturity

B-, C- and E-class organ-identity genes were taken from Swiss-Prot annotations (APETALA3/PISTILLATA/DEFICIENS/GLOBOSA = B; AGAMOUS = C; SEPALLATA = E). Sex panels were built from the 500 most sex-specific transcripts per side, where specificity was min(expression across all female samples) − max(expression across all male samples) in VST space; 388 transcripts were strictly female-specific and 25,110 male-specific by this criterion. Panel scores were the mean z-scored expression across panel members.

### Co-expression and time-course clustering

WGCNA was run on the 8,000 most variable staged transcripts (Langfelder & Horvath, 2008; signed, TOM-based, minimum module 50, merge height 0.25, power 4). Soft-threshold selection and the resulting gene dendrogram were shown in Figure S10. No power reached the conventional scale-free criterion of *R*² > 0.8; power 4, which gave the highest fit among the powers tested up to 10 (*R*² = 0.59), was used, and the module solution should be read with that in mind. Re-running the construction with identical parameters reproduced the published module assignment for all 8,000 genes. Genes outside the network were projected onto eigengenes and assigned by kME (kME < 0.5 treated as non-confident). Mfuzz was run with eight clusters per sex (Futschik & Carlisle, 2005) on replicate-averaged, gene-wise standardized profiles; opposite pairs required opposite centroid slopes and Pearson *r* ≤ −0.8. To ask when each program diverges, the mean variance-stabilized expression of a cluster’s member genes was computed separately in female and male samples at each shared stage and the difference taken as that program’s sex divergence; the Brown and Blue modules were processed identically as reference trajectories.

### Directed network and topology

GENIE3 (Huynh-Thu et al., 2010; 300 trees) was applied to 514 module transcription factors and the 6,000 highest-weight edges retained. Betweenness was computed in four conventions (directed/undirected × weighted/unweighted) to assess convention dependence, and a bottleneck score was defined as the maximum–minimum flow through each node (Floyd–Warshall max–min composition). The null model comprised 1,000 degree-preserving rewires (igraph; Csárdi & Nepusz, 2006; ‘sample_degseq’, method "vl", vertex names restored), giving an empirical *P* and Z per node. Inference stability was assessed over eleven networks: the primary model (full pipeline, seed 20261028, 300 trees) plus ten refits, eight further 300-tree networks (seven new seeds and the primary seed re-run from a different random-number state) and the primary seed re-run at nTrees = 100 and 1,000. Edge overlap and per-edge recovery were computed over the ten refits; the consensus network, the basins, the attractors and the clamp effects were computed over all eleven. For each fit the same rule-construction procedure was re-applied, the attractors recomputed, and the twenty edges were compared with the primary network by overlap.

### Boolean network

### Node set

Ten nodes were used: the three sequence-specific regulators (DELLA, ATHB-6, bHLH149), the two highest-kME hubs of the Brown module, the two highest-kME hubs of the Blue module, two representatives of the Pink module, and the single highest-kME early-specific transcription factor.

### Edge selection

Let W be the 514 x 514 GENIE3 weight matrix, with W_ij the inferred importance of regulator i for target j. For each target j, candidate regulators were restricted to nodes whose module assignment differed from that of j. Within-module edges were excluded because they were dominated by the co-expression structure that defined the module and therefore carry no bridging information between modules. Of the remaining candidates the two with the largest W_ij were retained. Where fewer than two cross-module candidates existed, the single candidate was duplicated so that every node received a two-literal rule.

### Edge sign

Each retained edge was signed by sign(rho_ij), the sign of the Pearson correlation between the two nodes across the 30 staged samples in variance-stabilized space. Signs were fixed once, from the full data, and were not re-estimated for any perturbation or resampling analysis.

### Rule form

Writing x_i for "node i is ON", a target j with regulators i and k was assigned one of three functions according to the sign pair. When both regulators were positively correlated, the target is ON if either is ON: x_j(t+1) = x_i(t) OR x_k(t). When both were negatively correlated, the target is ON only if neither is ON: x_j(t+1) = NOT x_i(t) AND NOT x_k(t). When the signs differ, the positively correlated regulator gates the negatively correlated one: x_j(t+1) = x_i(t) AND NOT x_k(t), with i the positive regulator. No node carried more than two literals and no constant rules were used.

### Update schedule

The default is synchronous, with all ten nodes updated from the same time step. The state space is therefore 2^10 = 1,024.

### Inference ensemble

Because 30 samples were used to rank 514 candidate regulators, a single GENIE3 weight matrix was one draw from an unidentifiable ranking, and we treat the ensemble rather than any one network as the object of inference. Eleven networks were built: the primary model (seed 20261028, 300 trees), eight further 300-tree networks (seven new seeds and the primary seed re-run from a different random-number state), and the primary seed re-run at nTrees = 100 and 1,000. For each, the same rule-construction procedure was re-applied and the attractors recomputed. Edge-level overlap was measured as the number of the 20 edges shared with the primary network, and per-edge stability as the number of refits recovering each of those 20 edges (Figure S12), and a consensus network was built by taking for each target the two regulators most frequently selected across the eleven fits.

Clamping results were reported as the change in the female-like basin fraction relative to the unclamped network, so that direction and magnitude can be separated.

### Attractors and basins

The synchronous map was iterated over the complete state space by an in-house simulator (written for this study because third-party enumerators impose their own state-ordering conventions, which we could not reconcile with the Hamming-distance matching below), and every attractor was verified to close on itself. The basin of an attractor was the number of states whose trajectory terminates in it; basin fractions were quoted over 1,024.

### Reference states

A scalar femaleness score was defined for each node as Delta_j = z(mean VST in female samples - mean VST in male samples), computed over the 30 staged samples. The female-like reference state was defined as the attractor that maximizes sum_j a_j Delta_j, and the male-like reference as the attractor that minimizes it. These two states were fixed once, from the unperturbed network, and every subsequent comparison - clamping, deletion, bootstrap and seed resampling - was made by Hamming distance to these fixed references rather than by recomputing a maximum within each perturbed network. This was the reason that perturbed networks can be described as "still containing the female-like state" even when their own score maximum lies elsewhere.

### Robustness analyses

### Logic sweep

all 1,024 realizations obtained by replacing each node’s operator with its dual, recording basins with and without DELLA clamped and a perfect-lock criterion (single attractor, Hamming 0 to the reference female state, full basin).

### Asynchronous update

30 runs of 10,000 steps of single-node flipped from random initial states, each run inverting one randomly chosen node per step, applied first to the primary network (Table S3) and then to each of the eleven networks (Table S14), with states classified by their synchronous basin and residence times from run-length encoding. *Node bootstrap*: 500 networks with randomly drawn module hubs. Both the logic sweep and the asynchronous protocol were repeated for each of the eleven networks, with attractors classified on the femaleness axis (Table S14). *Edge threshold*: 3,000–10,000 top edges, with betweenness ranks and a rebuild of the ten-node network from the thresholded matrix. *Dose response*: P(DELLA ON) = 1/(1 + exp(k(GA − GA0))), 21 GA levels, k ∈ {5, 10, 20}, GA0 = 0.5. *Deletion*: single, double and triple deletion with orphaned targets rewired to their next-best regulator.

### Composition analysis

Non-negative deconvolution of the B pool onto the twelve stage profiles used projected-gradient non-negative least squares (Lawson & Hanson, 1974); the design was rank-deficient and the solver returned a uniform composition, so the correction was not applied (see Discussion).

### Reproducibility

Analyses were run in R 4.5.2. Seeds: the primary network was inferred at seed 20261028 with 300 trees. The ten refits are eight further 300-tree networks (seeds 42, 1001, 1002, 1003, 2024, 9999 and 31415, plus the primary seed re-run from a different random-number state) and the primary seed at 100 and 1,000 trees. The downstream stochastic steps (Boolean simulation, bootstrap, asynchronous update, dose response) used seed 20261031. Scripts and intermediate objects are provided as supplementary material.

## Results

### Sex divergence was established before morphology resolves

Deep sequencing of 42 libraries yielded 336.58 Gb on the Illumina platform (Q30 ≥ 93.9% for every library) and 67.23 and 67.97 Gb on two PacBio SMRT cells. Assembly gave 57,740 non-redundant transcripts. ‘filterByExpr’ retained 55,256 of these across the 42 libraries; two failed stage groups (F02 and M04) were then removed, leaving 36 samples, 30 staged and 6 pooled. Principal component analysis of the 30 staged samples, with the two pooled groups (B and M_pool) projected in, separated the sexes on PC1 (42.0% of variance; Figure 2). At stage 1 the mean between-sex Euclidean distance in variance-stabilized space was 281.9 against a within-sex replicate distance of 85.2 (ratio 3.3; permutation *P* = 0.10, the floor at n = 3 versus 3 and therefore uninformative). The distance rose monotonically to 349.7, 393.8 and 491.0 at stages 3, 5 and 6 (1.74-fold overall), respectively, and the PC1 gap widened from 125 to 417 units.

**Figure 2.**
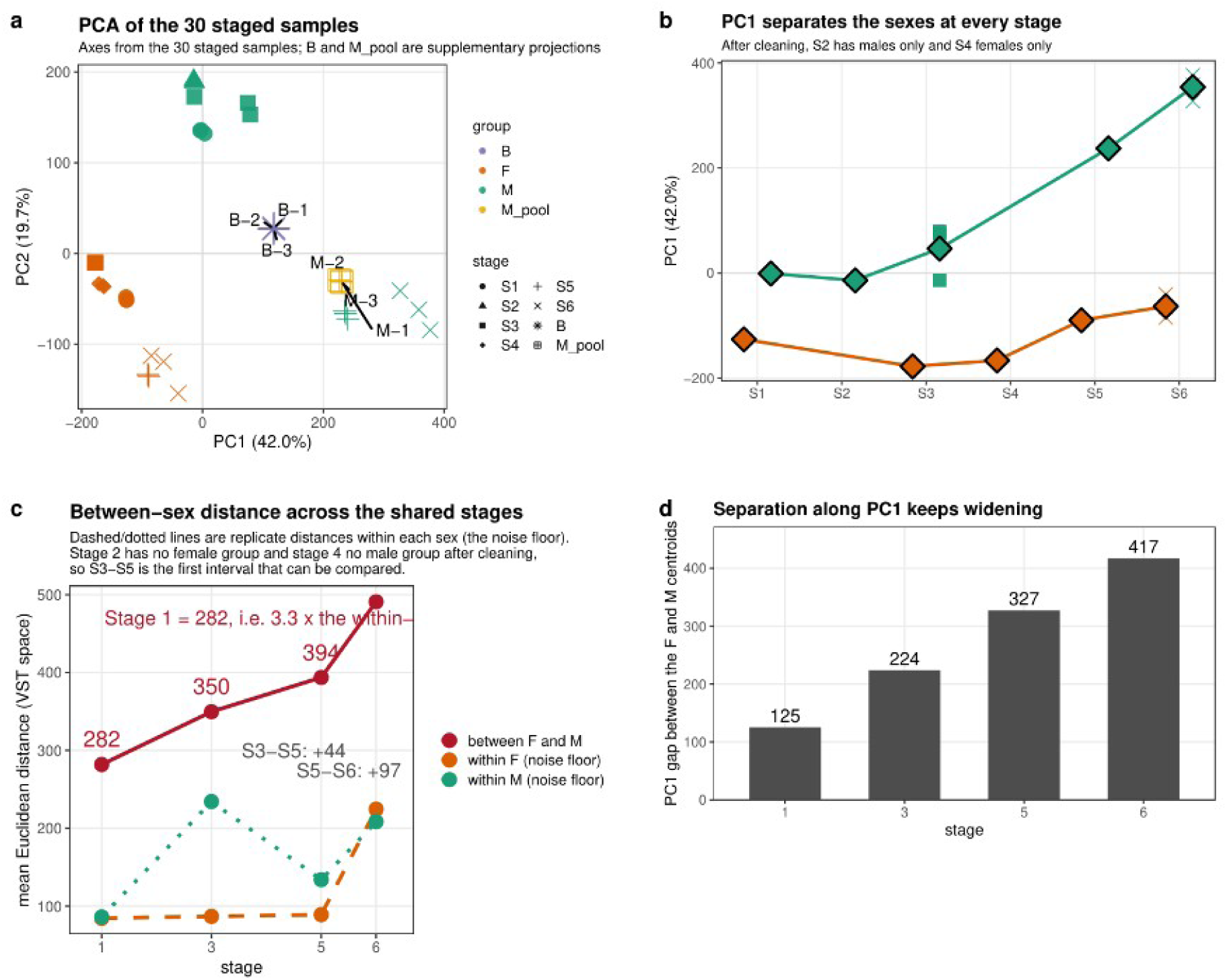
Sex divergence is established at the earliest stage. (a) PCA of the 30 staged samples, colored by sex and shaped by stage; the two pooled groups B and M_pool are projected into the same space. With three replicates per sex the permutation test on the stage-1 distance cannot fall below *P* = 0.10, so the test is uninformative at this sample size and the claim of early divergence rests on the effect size and on its recovery by independent pipelines. (b) Position of each stage along PC1, the sex axis. (c) Mean Euclidean distance between the female and male centroids across the shared stages, with within-sex replicate distances as the noise floor. (d) PC1 gap between the two centroids by stage. Values above the points in (c) and the bars in (d) are the distances in variance-stabilized space.

The *relative* separation did not increase: the between-sex to within-sex ratio was 3.31, 2.18, 3.53 and 2.27 at stages 1, 3, 5 and 6, respectively, the dips reflecting replicate heterogeneity, not a loss of difference. The number of sex-differential transcripts, however, rose steadily (14,326, 17,890, 23,260 and 28,595 at stages 1, 3, 5 and 6). Sex identity was fixed early; what expanded was the breadth, not the strength, of the sex-differential program.

The transcriptional status of stage 1 was then examined directly. Of 51 annotated B-, C- and E-class floral organ-identity genes with detectable expression, 19 of the 49 B- and C-class genes were already sex-biased at stage 1 (|log₂FC| ≥ 1, FDR < 0.05; Figure S2). Using marker panels built from the 500 most sex-specific transcripts per side, the six stage-1 libraries separated cleanly: every male library was male-panel-high and female-panel-low, and every female library the converse. Stage-1 buds were thus morphologically indistinguishable at the staging resolution used here while already being transcriptionally committed.

### Early and late programs were carried by largely disjoint modules

To ask which programs carry that early commitment, we clustered the time courses. Mfuzz (eight clusters per sex; 11,319 genes scored in both sexes) identified eight pairs of clusters whose centroids move in opposite directions over the shared stages. The dominant pair comprised a female cluster rising and a male cluster falling over the same interval (centroid *r* = −0.92; 198 genes). In total 611 genes belonged to oppositely moving pairs (Figure 3), and Figure S3 and Table S7 resolve the per-cluster timing of divergence.

**Figure 3.**
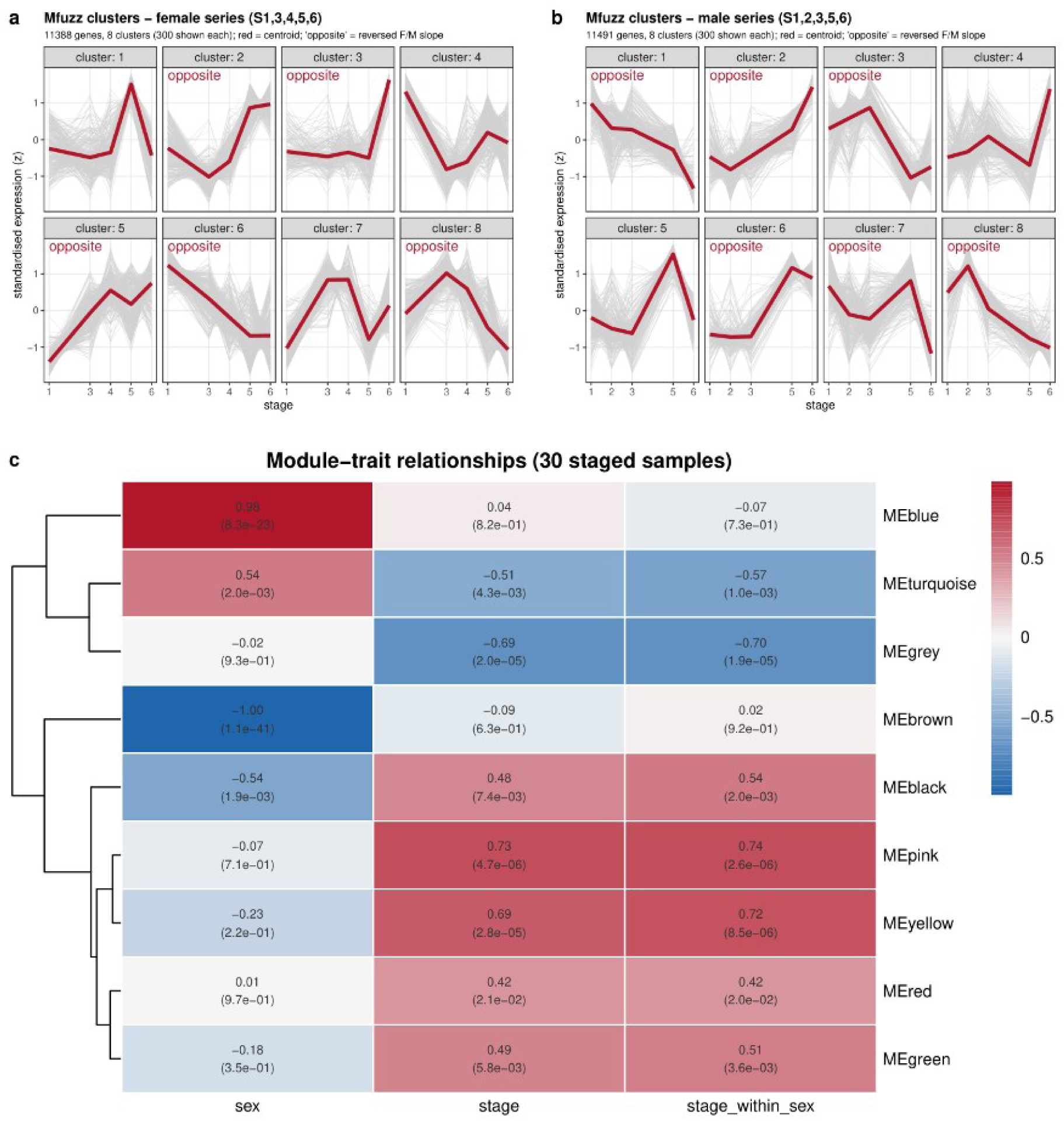
Early and late programs occupy distinct modules. (a) Mfuzz cluster centroids for the female series, eight clusters, on the four shared stages. (b) The same for the male series. Clusters marked ’opposite’ have reversed female and male slopes. (c) Module–trait relationships for the nine WGCNA modules, with Pearson *r* and *P* in each cell. MEgrey is the unassigned pool, not a co-expression module, and is not interpreted.

WGCNA (8,000 most variable transcripts; power 4) yielded nine modules, although the scale-free fit reaches only *R*² = 0.59 at that power (Figure S10), so the partition was heuristic. Two were almost pure sex modules: Brown (module–trait *r* = −0.999 with sex) and Blue (*r* = +0.985). Their early-differential members were perfectly directional: all 184 early-differential members of Brown were female-down and all 173 of Blue were female-up. Four further modules tracked developmental stage (Pink *r* = 0.73; Yellow 0.69; Green 0.49; Red 0.42).

Comparing the full stage-1 differential set with the 1,757 transcripts that were differential only at stage 1 confirmed the decoupling. The full set was concentrated in the sex modules (Brown 2.27-fold, Blue 2.06-fold; hypergeometric *P* < 10⁻³⁰⁰), whereas the early-specific set was concentrated in the stage-correlated Pink module (2.35-fold, *P* = 6.5 × 10⁻²⁵) and only weakly in Brown (1.25-fold, *P* = 2.7 × 10⁻³). The earliest sex-differentiating transcripts were thus interwoven with a developmental-timing program; sex determination here was better described as the sex-specific modulation of a shared developmental clock than as the activation of a sex-specific module.

This broadening was not uniform across programs. Taking each Mfuzz cluster and asking when its member genes diverge between sexes, the Brown and Blue modules already sit at 83% and 75% of their final separation at stage 1 (−1.23 and +1.27 VST units) and changed little thereafter. Six of the eight temporal clusters, by contrast, started near zero and fanned out progressively (cluster 7: −0.35 to +2.66; cluster 3: −0.02 to −1.66; Fig. S3). The sex modules therefore carried the early decision, while the temporal programs were elaborated afterwards.

### A topology screen nominates three sequence-specific regulators

GENIE3 inference among 514 module transcription factors (6,000 highest-weight edges; Figure S9) identified six nodes that bridged the Pink module and at least one of Brown or Blue. These six ranked highest, all 32–167 standard deviations above a degree-matched null (Figure S6; 1,000 rewired networks, empirical *P* = 0.001, the minimum attainable). The same six candidates under different graph conventions were compared in Figure S1 and Table S1. Three were sequence-specific regulators: M_28308 (Blue; annotated as the DELLA protein GAIP-B of *Cucurbita maxima*, GRAS domain), M_36215 (Brown; the homeobox-leucine zipper ATHB-6) and M_58597 (Pink; bHLH149). Three were not: M_32650 was eukaryotic peptide chain release factor 1-3 (its symbol *ERF1-3* denotes a translation-termination factor, not an ethylene-response factor), and M_23786 and M_52082 were the α and β subunits of general transcription factor IIE. The latter three were constitutively expressed and were excluded; perturbing them would model a collapse of global translation, not a sex switch. It was this annotation filter, together with the null-model support, that defines the regulatory set carried forward.

### The primary model: a ten-node network with three attractors

The primary model was a ten-node network - three regulators, two hubs each from Brown and Blue, two Pink representatives and the highest-kME early-specific factor - and has three attractors (Figure S11). It was fitted at seed 20261028 with 300 trees; the ten refits built from other seeds, and the attractors of the eleven together (the ensemble), were given in Tables S11 and S12. The female-like state was a stable fixed point occupying 28.1% of state space (Figure 4); the male-like state was a stable fixed point occupying 15.6%; the remaining 56.2% belongs to a two-state oscillation, interpreted here as an uncommitted condition, not a third sex. These were the primary model’s fractions, not an ensemble estimate. In the female-like state DELLA was ON, ATHB-6 and bHLH149 were OFF, the Brown hubs were OFF and the Blue hubs were ON. Which of the three regulators, if any, holds the decision was the next question.

**Figure 4.**
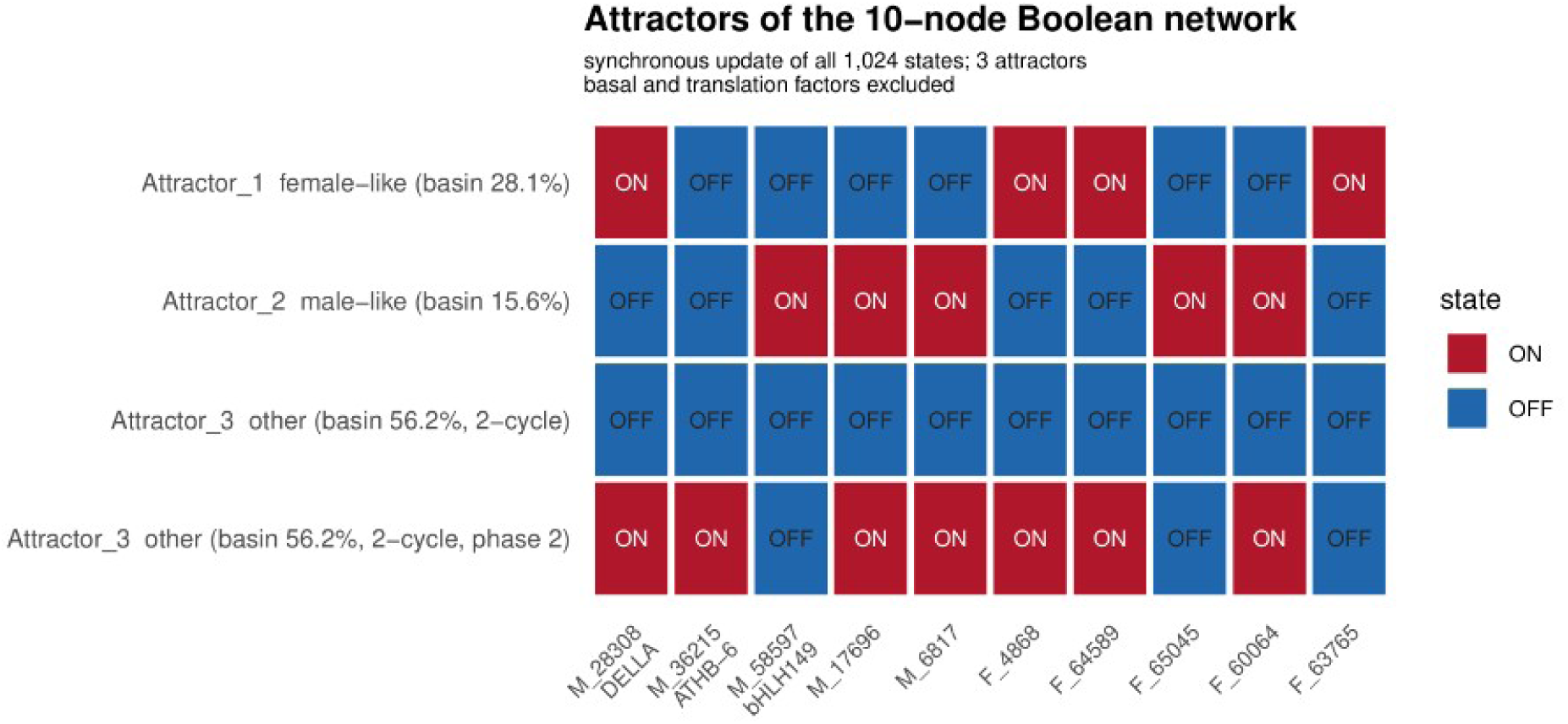
Attractor landscape of the primary ten-node Boolean network (seed 20261028, nTrees 300; red, ON; blue, OFF). Attractors of the ten other independently inferred networks are listed in Table S12. Three attractors: a stable female-like fixed point (28.1%), a stable male-like fixed point (15.6%) and an uncommitted two-state oscillation (56.2%), shown as both of its phases. Node labels give the transcript identifier and, for the three regulators, the gene name.

### DELLA sets the probability of the female state

In the primary model, clamping DELLA ON collapses the system onto the female-like attractor (100% of state space; Figure 5); clamping it OFF leaves the female basin at 18.8%. Across the eleven independently inferred networks we defined the *direction* of a clamp as the sign of the change in the female-like basin relative to the same network without clamping. By that definition both effects have the same sign in every network (Figure S13a). Clamping DELLA ON never reduced the basin: it raised it in nine of eleven networks, by +4 to +91 percentage points, and left it unchanged in two. Clamping OFF never raised it: it lowered it in eight, by 3 to 14 points, and left it unchanged in three. The unchanged cases are not failed clamps. In those wirings DELLA was present and regulates two to three targets (Figure S13b), but forcing its state alters neither the attractor set nor the size of its basins, so the clamp was dynamically redundant, not ineffective. Magnitude was a separate question: complete collapse to a single female-like attractor occurs in four of the eleven networks (Figure 6c). DELLA therefore behaves as a gate that sets the probability of the female state, not as a switch that determines it. The sign of its effect was a property of the ensemble; the size of the effect was a property of the particular network inferred.

**Figure 5.**
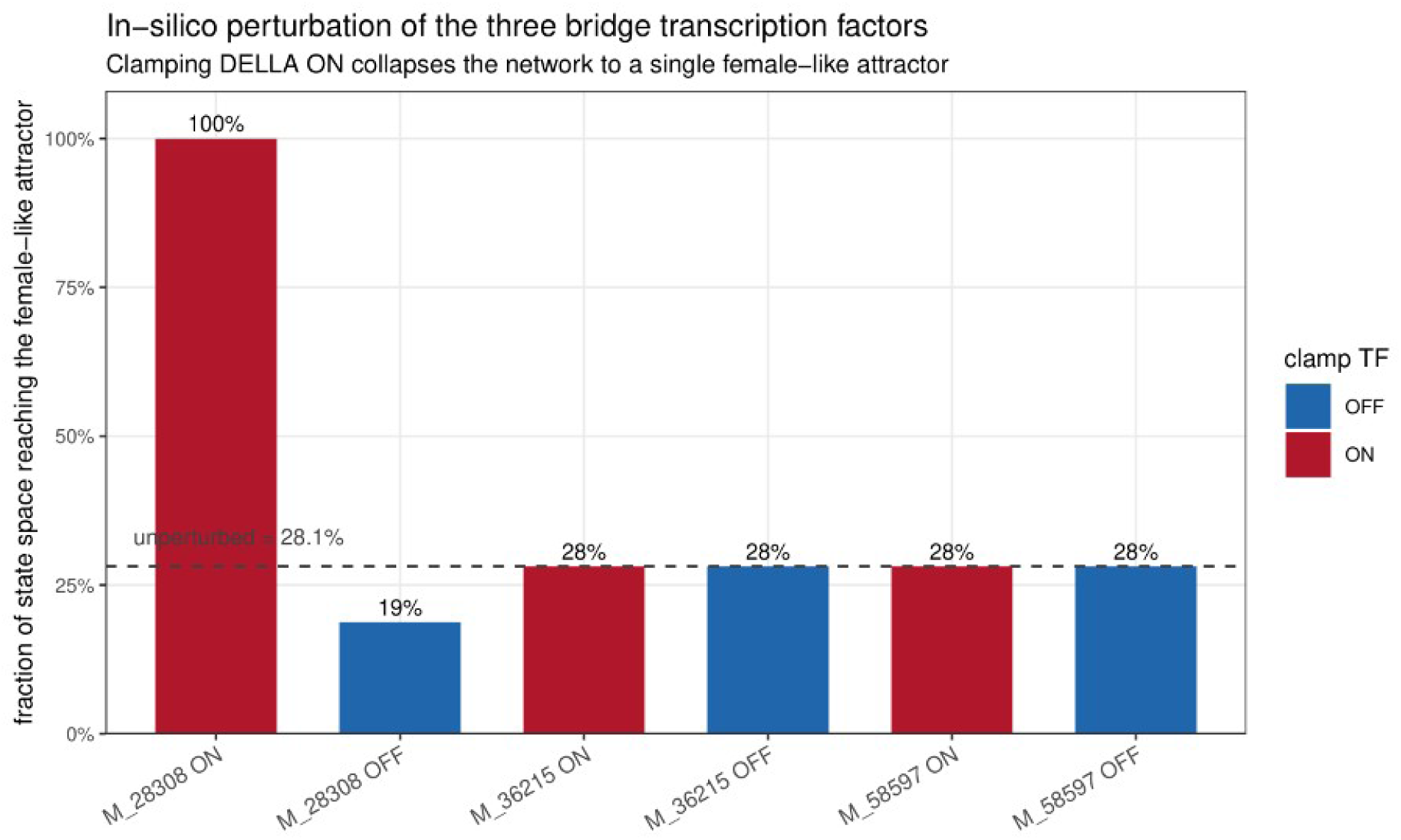
The DELLA clamp, shown for the primary network (seed 20261028, nTrees 300). Basin of the female-like attractor after clamping each of the three regulators ON or OFF. Clamping DELLA ON collapses the network to a single female-like attractor.

**Figure 6.**
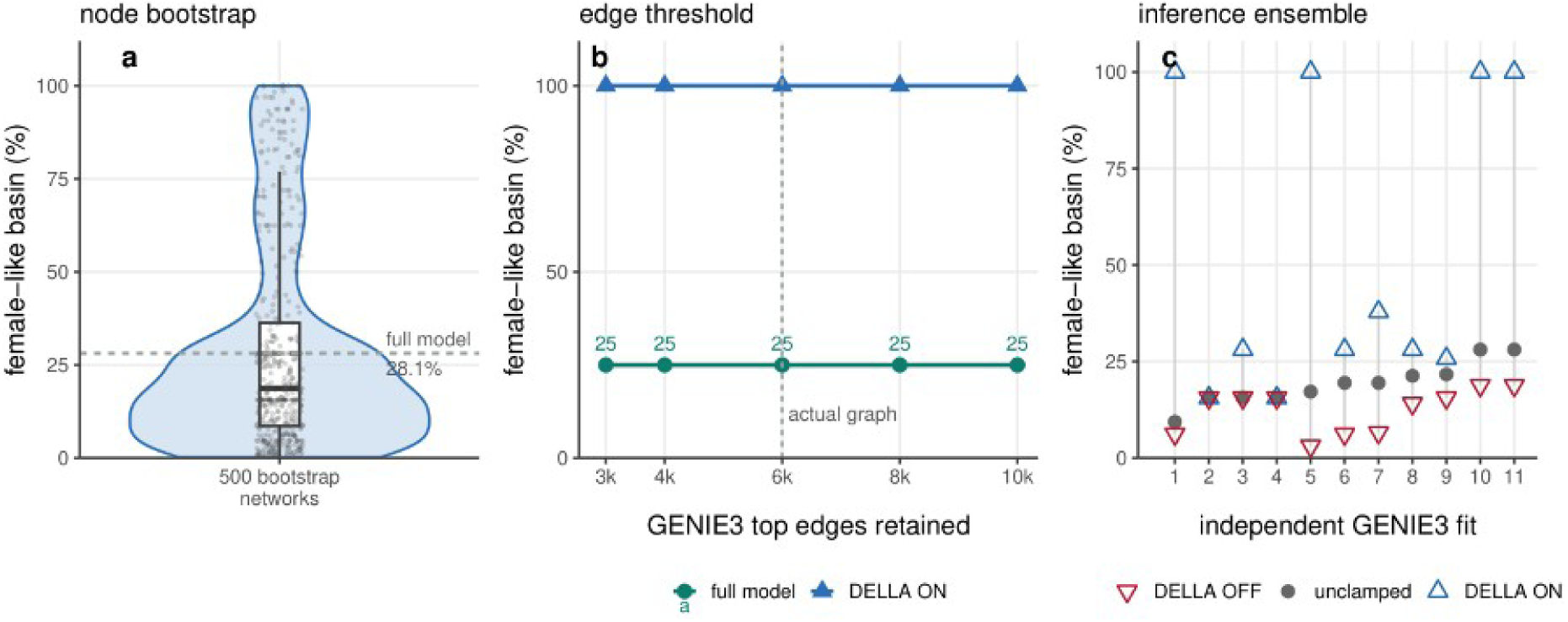
Robustness of the dynamical result. (a) Female basin across 500 node-bootstrap networks (median 18.7%, IQR 8.6–36.3%); DELLA-ON monotonic in 478 of 500. (b) Edge-threshold sweep. (c) Female-like basin fraction for eleven independently inferred GENIE3 networks, each shown unclamped (gray circle) and after clamping DELLA ON (blue triangle) or DELLA OFF (red triangle). Clamping ON never lowers the basin and clamping OFF never raises it, but the magnitude ranges from no change to complete collapse. Figure S13 shows the same data as changes and gives the parameters of every network.

In the primary model, clamping ATHB-6 or bHLH149 in either direction leaves the female basin at 28.1% (Table S5), unchanged from the unperturbed network. DELLA was therefore the only node whose forced state alters the basin structure. In the primary model, replacing the binary clamp by a sigmoid input, P(DELLA ON) = 1/(1 + exp(k(GA − GA0))), and scanning 21 GA levels at three steepnesses, the female basin rises smoothly and proportionally with DELLA occupancy between the two limits (18.8% to 100%). DELLA therefore behaves as a graded gate that sets the probability of the female state, with the binary lock as the limiting case P → 1.

### What survives resampling

A GENIE3 fit was one draw from an edge ranking that 30 samples cannot pin down, so every statement above was read against the ensemble’s spread.

Four checks fall into two groups: three perturb how a fixed network was updated or which hubs it contains, and the fourth changes the inference itself. In the primary model, random asynchronous updating (single-node flips, 30 runs of 10,000 steps; Figure S8, Table S3) reproduces the basin sizes almost exactly: 28.3% female, 15.2% male, 56.5% uncommitted, with median residence times of 4.2, 3.2 and 5.0 steps.

Across all eleven networks the asynchronous female basin matches the synchronous value to within 0.4 percentage points (Table S14). Flipping each node’s operator across all 1,024 sign-consistent realizations of the primary network (Figure S7, Table S2) left the qualitative result intact. Clamping DELLA ON never reduced the female basin in any realization, and increased it strictly in 832. A perfect single-attractor lock occurred in 256 realizations, or 512 under the weaker criterion of Table S14; the lock rate fell from 100% with the inferred all-AND logic to 70% with one OR node and 51% with two. Rebuilding the network 500 times with randomized module hubs (Figure 6; Table S4) gives a median female basin of 18.7% (IQR 8.6– 36.3%), DELLA-ON monotonicity in 478 of 500 networks (95.6%) and a perfect lock in 137. The remaining question was how much depends on the inference itself, so we refitted the network ten times - eight further seeds at nTrees = 300, plus the primary seed re-run at nTrees = 100 and 1,000 - giving eleven networks in all. The individual networks differ substantially. Each refit recovers only 8 to 12 of the 20 edges of the primary network (median 10), and the ten refits together select 52 distinct edges (Figure S12a). At the level of single edges the picture was starker still: one edge was recovered by all ten refits, one was recovered by none, and eight were recovered by exactly six (Figure S12b). Figure S15 resolves this target by target and Table S13 gives every edge. Raising or lowering nTrees does not help; at the primary seed, 100 and 1,000 trees recover 8 and 11 edges respectively, no better than a change of seed. Across the ten refits the female-like basin ranges from 9.4% to 28.1%. A consensus network, built by taking for each target the two regulators most often selected across the eleven fits (Figure S15c), recovers the original three-attractor structure with basins of 28.1%, 15.6% and 56.2%. It summarizes edge stability only.

The number of attractors was not invariant: it ranges from three to eight across the eleven networks (median four) and does not track the rule composition (Spearman ρ = 0.05 against the number of OR-coded nodes). What was invariant was their ordering (Figure S14): in all eleven the largest basin belongs to the uncommitted state, never to a sex, and holds 34-57% of the state space, the two sex states being minorities throughout (Figure S14b). The remaining attractors were peripheral, the three largest basins covering 64-100% of state space and the smallest holding 0.8% (Figure S14c). The three-attractor landscape of Figure 4 was thus the simplest member of a family, and the framework for reading the field variant.

### Spontaneous sex conversion moves the downstream module but not the gate

In the field population, we observed male plants producing flowers with a female-like morphology (enlarged ovaries and arrested anthers). Strikingly, these feminized flowers often developed immediately adjacent to a fully opened normal male flower on the same shoot (Figure 7c). Because these adjacent flowers share the genotype of a single plant and a common macro-environment, the contrast excludes whole-plant genetic and hormonal differences as the cause: whatever differs must arise at or below the level of a single meristem.

**Figure 7.**
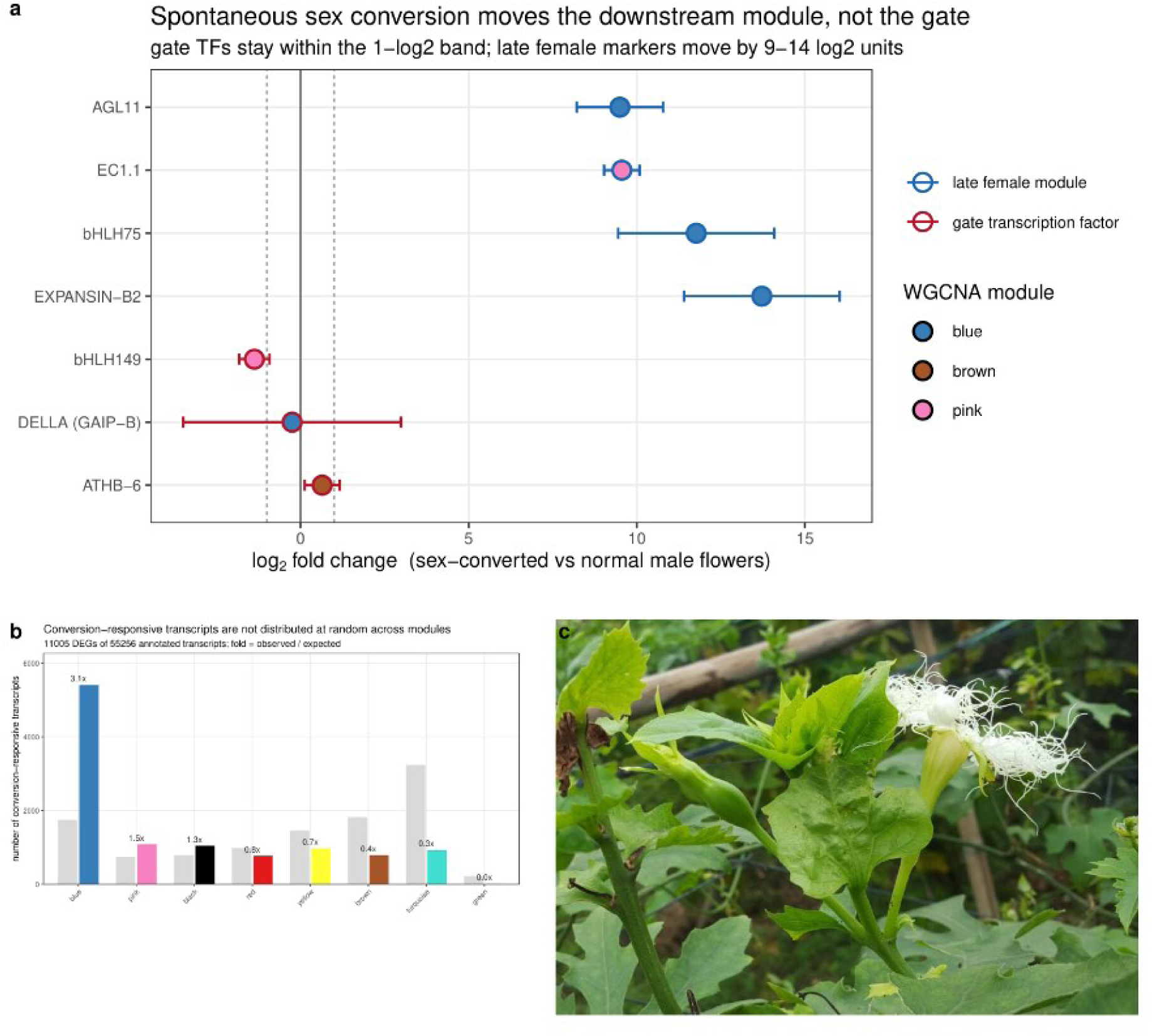
Spontaneous sex conversion moves the downstream module but not the gate. (a) log₂ fold change with 95% CI for the three regulators and four late-female markers, comparing spontaneously sex-converted flowers with normal male flowers. (b) Distribution of conversion-responsive transcripts across co-expression modules. (c) Field photograph of a spontaneously feminized flower with an elongated ovary (left) and a normal male flower (right) borne on the same shoot; their pedicels meet at the node below. The transcriptomes in (a) and (b) are from a pool of such feminized flowers, not from the individual flower shown.

**Figure 8.**
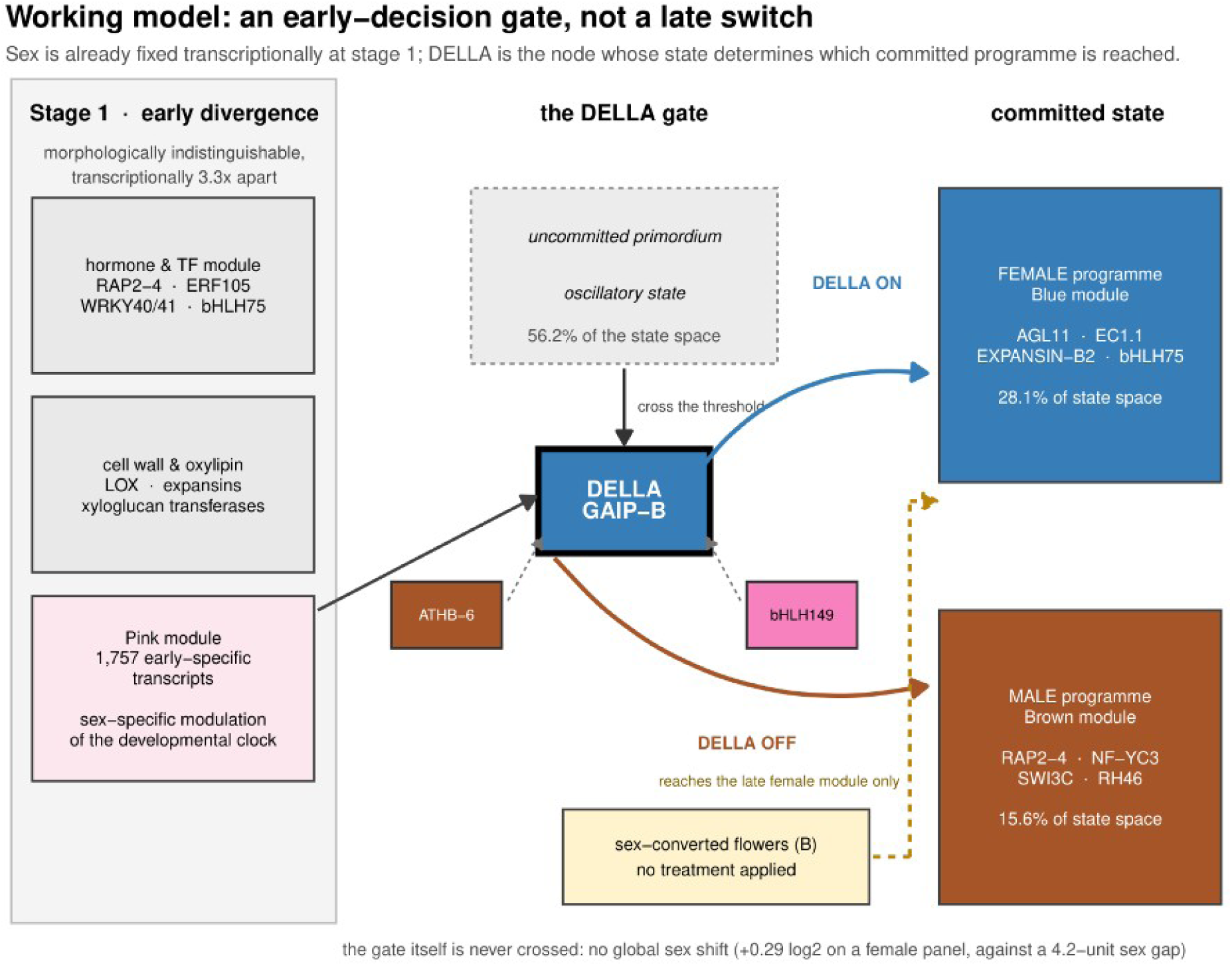
Working model. Early transcriptional divergence, a graded DELLA-dependent gate, and the committed female and male programs; spontaneous sex conversion is shown as a local bypass driven by stochastic excursions from the oscillatory uncommitted state. Its four steps - screen, coarse-grained model, robustness analyses, external validation - apply to any developmental decision, not only to sex.

Against the normal male pool, these sex-converted flowers showed 11,005 differential transcripts (Figure 7a; Table S10). Their global transcriptional profile nevertheless remained strongly male-like. On a fixed 800-transcript female panel, a different panel from the 500-per-side pair used above, they scored 4.97 against 4.69 in the control (+0.29 log₂ units; the female-versus-male gap was 4.2). Their composite sex score was marginally lower than the control (3.99 versus 4.08). At the level of the three regulators, DELLA was unchanged (log₂FC = −0.25, FDR = 0.92) and ATHB-6 was marginal (+0.64, FDR = 0.034); bHLH149 was modestly repressed (−1.37, FDR = 1.9 × 10⁻⁸).

In the same comparison, however, the downstream carpel-execution markers moved by an order of magnitude: *EXPANSIN-B2* +13.7, *bHLH75* +11.8, *EC1.1* +9.6 and *AGL11* +9.5, all with FDR < 10⁻¹⁷. These genes were silent in every male stage. The response was module-biased: conversion-responsive transcripts were 3.1-fold enriched in the female-high Blue module (FDR ≈ 0) and relatively depleted in the male-high Brown module (0.43-fold). This bias was descriptive: the pool was developmentally confounded (Discussion). The strongest evidence that the gate itself was not crossed was the behavior of DELLA together with the globally male-like transcriptome, although a bulk comparison cannot tell a local oscillation from a cell-autonomous epigenetic event.

## Discussion

The evidence falls into three tiers, and they should be separated before any single result is interpreted. The first is observational and rests on the data: sex-biased transcription is established at the earliest stage sampled, the early and late programs are carried by largely disjoint modules (Table S8), and spontaneously feminized flowers execute a female organ program without moving DELLA. The second is inferential: the attractor landscape, and the direction - though not the magnitude - of the effect of clamping DELLA. The third is hypothetical: the local bypass we propose for the mosaicism, and the causal role of DELLA itself. Nothing in the third tier is required for the first, so a reader who rejects the hypothesis can still accept the observations.

### Sex is determined before morphology resolves

The most robust finding concerns timing. The transcriptome of male and female buds has already diverged while the buds remain morphologically indistinguishable. Of 49 B- and C-class floral organ-identity genes, 19 were already sex-biased at stage 1; the number of sex-differential transcripts increased afterwards, but relative separation did not. Sex identity is set early; what follows is elaboration. The same pattern holds in the congener *T. pilosa*, where sex-biased genes are roughly fifteen-fold more numerous in flower buds than in open flowers (Zhao et al., 2024), so the concentration of the signal in the bud is not an artefact of our sampling.

Two consequences follow. First, any intervention in sex determination has an earlier window than the classical organ-arrest model implies. That model focuses on the abortion of stamens or carpels because abortion is the first visible sexual sign; our data place the decision before that sign appears. Second, the early bud is not a bisexual phase in which both organ programs run at once. Morphology is unresolved while the transcriptome is already biased. Morphological indistinguishability does not mean molecular indecision.

The model also contains an uncommitted state occupying more than half of the network’s state space. In botanical terms this corresponds to the developmental plasticity of the early floral meristem: small perturbations do not immediately push it into male or female but allow it to move within an undecided region. This explains a common field observation—why some treatments produce intermediate flowers rather than clean reversals (Korpelainen, 1998). Intermediate flowers are not failed experiments. They are what a system still inside its buffer zone produces.

### DELLA is a gate that sets probability, not a switch that determines outcome

In the classical master-regulator model, knocking out one gene produces a clean sex reversal. The data give a different picture, in which DELLA behaves more like a dimmer than a switch. In the primary network clamping it ON collapses the system to the female state and clamping it OFF leaves 18.8%, while a graded input scales the female basin between the two (Figures 5 and S4). What it changes is not the outcome but the probability. We have not tested this causally. No mutant, transgenic line or virus-induced silencing was generated for DELLA, so its role rests on three things: its position in the inferred network, the response to clamping across eleven independently inferred networks, and the observation that feminized flowers leave it unchanged. Across the eleven networks the two clamp directions are symmetric: raising DELLA never lowered the female basin and lowering it never raised it. Across the 1,024 operator realizations they are not: the share in which lowering DELLA still raised the female basin ranges from 28% to 69% across the eleven networks (Table S14). The ensemble therefore constrains the inference, the operator sweep only the ON direction. The coarse-graining check leaves the network-level direction intact under the cross-module restriction: with one to three regulators per target the clamped ON basin stays at or above the unclamped one and OFF at or below it; same-module regulators invert the OFF response (Figure S17; Table S15). DELLA is a gate on the female side within the inferred logic, and we do not claim that removing it drives the system to male. A functional test should show a shift in the proportion of female flowers, not an all-or-none reversal.

DELLA represses GA signalling (Achard & Genschik, 2009; Sun, 2011; Daviere & Achard, 2013), so more GA means less DELLA. DELLA dosage therefore translates GA signal strength into the probability of female formation. It explains why GA treatments give partial or unstable reversals rather than all-or-none sex changes, and why their outcome varies between laboratories, seasons and cultivars. It also has molecular support. The cucumber DELLA homologue *CsGAIP* is enriched in stamen primordia and represses the B-class floral homeotic genes *AP3* and *PI* (Zhang Y et al., 2014). Because GA promotes male flower formation while DELLA represses GA signalling (Boualem et al., 2008; Martin et al., 2009), a DELLA gate links the GA/ethylene balance directly to the probability of female commitment.

### A local bypass explains developmental mosaicism

The most direct evidence for a probabilistic element in sex commitment comes from the field: normal male and feminized flowers developing side by side on the same shoot (Figure 7c). Because both are borne on the same plant, whole-plant genotype and whole-plant hormonal gradients are shared, so whatever differs must act at or below the level of an individual meristem.

A paradox emerges from the transcriptome of these feminized flowers. Globally their profiles remain close to those of normal male flowers and DELLA is unmoved, yet at the organ level they initiate a female morphogenetic program, with massive induction of *AGL11* and *EXPANSIN-B2*. How can a tissue execute a female fate while the systemic state remains male?

The network model offers one candidate resolution, which we advance as a hypothesis rather than a demonstration. The uncommitted state of the model is an oscillation rather than a fixed point, so the network does not rest at a single configuration; if a local perturbation coincides with the phase at which the carpel-execution module is permissive, the downstream program could be engaged locally while the systemic DELLA state stays off. Oscillatory dynamics of this kind control fate decisions elsewhere, from Hes1 in neural progenitors to p53 in cell-fate choice (Hirata et al., 2002; Purvis et al., 2012). We emphasize what the model does not do: it is deterministic, it has no spatial structure and no partial states, and it therefore cannot by itself generate the mosaicism we observe. Testing a phase-dependent version would require a spatially explicit, stochastic extension.

A cell-autonomous epigenetic event is an equally plausible explanation and cannot be excluded. The melon *F* locus, a transposon-induced epigenetic change, produces exactly this kind of mosaic (Martin et al., 2009). Distinguishing the two mechanisms would require lineage tracing or single-meristem sequencing rather than bulk tissue.

What the observation does establish is that organ morphogenesis is not an all-or-nothing systemic command: a flower can build an ovary while its bulk transcriptome remains male. That conclusion holds whichever of the two local mechanisms proves correct.

### What the basin structure does and does not mean

The basin structure is easily over-read. In the primary model the female-like basin (28.1%) exceeds the male-like one (15.6%), but this describes the decision layer under random initial conditions, not a population sex ratio: in the field the initial state is set by stage, resources and environment, and is far from random. The asymmetry is therefore a testable prediction - randomize the initial states and the female proportion should approach 28.1% - not an explanation of the male-biased flowering seen in cultivation.

Two features of the attractor census carry more biological weight (Figure S14).

First, the largest basin belongs to the uncommitted state in all eleven reconstructions, and both sex states are minorities in all eleven. This follows from the rule composition: the inferred rules are overwhelmingly repressive, with seven to ten of the ten nodes coded as NOR and essentially no pair of co-activating regulators, so the resting configuration of the network is *off*. Read developmentally, sex commitment is an active departure from a poised default rather than the default itself - which is what the morphological record shows, since buds remain ambiguous for several stages while the earliest stage sampled already carries both organ programs, partially expressed. Second, the ordering survives where the count does not: networks with three attractors and networks with eight agree on which state dominates, even though their wiring overlaps by only half. That agreement is the signature of a threshold system rather than a switch, and it is why the three-attractor form of Figure 4 is the canonical minimal case rather than the only one.

The peripheral attractors, each under 8% of the state space, are where a rare outcome such as the field variant would sit; we note the correspondence without claiming that the model predicts it.

Polyploidy supplies the context for all of this: with eight homeologs per locus, dosage is distributed across copies rather than set by two alleles, which makes dosage continuous and converts a switch into a graded threshold. The transcriptome carries a trace of the redundancy, with 34.7-37.6% of the conserved orthologues present as more than one transcript (Table S9a), although this is far short of the eight copies an octoploid could carry and multiple isoforms contribute to the same signal. Its boundaries are those of any coarse-grained abstraction: a graded response in a Boolean model does not establish cooperativity, and a topological screen does not establish rank order.

### Why network centrality ranking should not be treated as a biological conclusion

Centrality ranks are not reproducible in the sense that matters. The ordering of the six candidates changes between graph conventions (rank correlation −0.26; Figure S1, Table S1), and three of the six are basal transcription or translation factors rather than sequence-specific regulators. DELLA ranks among the five highest-betweenness nodes of the 514 under every convention, but centrality served only as a screen; no conclusion depends on it. The two screens for this species select disjoint sets: none of the eleven genes nominated by differential expression (Hu et al., 2020) is among the three regulators nominated here by network position, since the two rank different quantities.

### What generalizes beyond this species

The workflow carries over to other systems. The screen is non-committal, because topology proposes candidates and no conclusion depends on a centrality rank. The model is coarse, encoding only whether a relationship exists, its sign and its response to perturbation. And validation is external: a model tested only against its own training data has not been tested.

### Predictions that remain untested

Three predictions follow. Randomizing the initial state should give a female-like outcome in about 28% of cases. Perturbing a hub other than DELLA, such as F_4868, should move the basin without moving DELLA, whereas perturbing DELLA should move both. Graded gibberellin should shift the proportion of female flowers monotonically, not switch it.

### Limitations

The study is observational: no mutants or transgenic lines were generated. The Boolean model is a coarse abstraction: binary states, synchronous update, at most two cross-module regulators per node, rules inferred from correlation sign. Its attractor structure is a hypothesis about landscape topology, not a quantitative prediction; in particular the uncommitted state is a limit cycle whose biological counterpart is inferred by analogy. Deleting DELLA in silico gives inconsistent results, so we do not use deletion as evidence. Only four stages were shared after quality control. The sex-converted pool is developmentally confounded and its deconvolution failed. The regulatory network itself is not identifiable from 30 samples (Figures S12-S14), so all dynamical statements are ensemble-level and no claim rests on the exact basin fractions or the wiring of any single network. The operator sweep constrains only the ON direction (Discussion, Table S14): the OFF response is a property of the inferred logic, not of the logic family. The cross-module restriction is a structural assumption, not a finding (Figure S17; Table S15). Module eigengenes are near-collinear with sex (*R*² = 0.999 for Brown), making mediation analysis unidentifiable; we did not use it. Sample size (n = 3, 30 staged samples) limits inferential statistics, and staging was done by one observer.

None of these limitations touches the central observation—that transcriptional sex divergence precedes morphological divergence and that natural decoupling occurs in the field—which rests on a large, internally replicated effect and is confirmed by independent pipelines (14,203 of 14,326 DESeq2 calls recovered by limma-voom (Figure S5, Table S6); Jaccard 0.953).

**Table 1.** The six bottleneck candidates: topological parameters and stage-1 differential expression. The three basal or translation factors are marked as excluded from the dynamical model.

| **#** | **Transcript** | **Mod.** | **kME** | **Betw.** | **Bottl.** | **log2FC (S1)** | **FDR** | **Annotation** |
|---|---|---|---|---|---|---|---|---|
| 1 | M_23786 | brown | 0.777 | 0.0364 | 0.029 | -0.43 | 8.55e-03 | -- |
| 2 | M_28308 | blue | 0.754 | 0.0417 | 0.017 | 1.37 | 2.02e-18 | DELLA protein GAIP-B |
| 3 | M_32650 | pink | 0.798 | 0.0577 | 0.032 | 0.49 | 2.45e-07 | Eukaryotic peptide chain release factor... |
| 4 | M_36215 | brown | 0.786 | 0.0452 | 0.028 | -2.95 | 2.50e-32 | Homeobox-leucine zipper protein ATHB-6 |
| 5 | M_52082 | pink | 0.891 | 0.0331 | 0.018 | 0.26 | 9.49e-02 | -- |
| 6 | M_58597 | pink | 0.802 | 0.0394 | 0.027 | -0.75 | 5.29e-02 | Transcription factor bHLH149 |

*Transcript identifiers are abbreviated: M\_, assembled from the male long-read library; F\_, from the female library (see Methods).*

## Data availability

Raw sequence data have not yet been deposited in a public repository; accession numbers will be supplied before publication. The transcript-level count matrix from which every analysis starts (57 740 assembled transcripts across the 42 libraries, with read counts, FPKM and functional annotation), together with the analysis code, the Boolean model, the processed tables and the figure files, is deposited at the Science Data Bank (ScienceDB) as a single record. During review that record is available to the editors and referees at https://www.scidb.cn/anonymous/916a566b678f22aeaf5c25ae69243e9d; it will be released publicly with a DOI on acceptance. Thirty-six of the 42 libraries passed quality control and were used in this study, and no sample received any hormone or chemical treatment.

## Code and model availability

The Boolean model is provided in portable form in Model/, in three layers. Model/primary/ holds the network reported in the text: rules_boolnet.csv loads with BoolNet::loadNetwork (Müssel et al., 2010) and simulates the network without any other file from this study, with its node table, its 20 GENIE3-weighted edges and its attractors. Model/ensemble/ holds the eleven independently inferred networks (parameters, rules, attractors, edge recovery) and Model/sensitivity/ the coarse-graining sweep; a README maps every file to the figure or table it underlies. The code is archived as Code_and_model.zip, scripts grouped by stage, each stating its inputs, outputs and random seed. The archive also carries the processed tables and verify_numbers.py, which recomputes the 26 headline numbers of this paper from those tables in seconds, without the raw reads. Typesetting scripts are excluded. The code, the model, the processed tables, the count matrix and the figure files are deposited at the Science Data Bank (ScienceDB) as a single record; during review that record is available to the editors and referees at https://www.scidb.cn/anonymous/916a566b678f22aeaf5c25ae69243e9d, and it will be released publicly with a DOI on acceptance.

## Acknowledgements

We thank Biomarker Technologies (Beijing, China) for library preparation, sequencing on the PacBio and Illumina platforms, and the initial read processing, and the staff of the Guangxi Botanical Garden of Medicinal Plants for maintaining the field collection.

## Author contributions

X.G., Y.H. and J.W. designed the study. F.F. and Y.H. performed the field sampling and the sequencing analysis. M.O., Y.H. and F.F. carried out the transcriptome assembly and the differential expression analysis. Z.Q. and J.W. built the Boolean model and the robustness analyses. Z.Q. and B.Q. wrote the manuscript with input from all authors.

## Supplementary figure and table legends

**Figure S1.** Betweenness under different graph conventions. The same six candidates are shown under the directed, edge-weighted ranking used in Table 1, the undirected, unweighted collapse, and the degree-matched null model. Absolute values are not comparable across the three because they are not the same quantity; the rank correlation between the two ranking conventions is −0.26, and the ranks reorder accordingly.

**Figure S2.** Stage-1 organ-identity genes and sex-panel scores. (a) Heat map of B-, C- and E-class floral organ-identity genes with stage-1 and stage-5 contrasts. (b) Male versus female panel scores for every library.

**Figure S3.** Per-program sex divergence across the four shared stages. For each Mfuzz female cluster the female-minus-male centroid difference of its member genes is plotted at stages 1, 3, 5 and 6, with the Brown and Blue modules as reference trajectories.

**Figure S4.** DELLA dose response. Female-like basin as a function of GA level under a sigmoid DELLA input at three steepnesses (k = 5, 10, 20). The horizontal dashed line marks the basin obtained by clamping DELLA OFF (18.8%).

**Figure S5.** Stage-1 differential expression by two independent pipelines (DESeq2 and limma-voom).

**Figure S6.** Degree-matched null model. Betweenness of the three regulators in 1,000 rewired networks.

**Figure S7.** Logic-operator sweep of the primary network across the 1,024 sign-consistent realizations. (a) Female-like basin after clamping DELLA ON in every realization; the clamp never reduced the basin and strictly increased it in 832. (b) Share of realizations in which clamping DELLA ON produces a perfect single-attractor lock, as a function of how many nodes are wired with OR instead of AND.

**Figure S8.** Asynchronous updating of the primary network. (a) Trajectories of individual asynchronous runs (single-node flips), which roam between the three basins rather than settling in one. (b) Mean residence time per basin, in asynchronous steps.

**Figure S9.** The topology screen. GENIE3 directed network of 514 transcription factors, pruned to the 1,200 strongest edges (423 nodes shown). Node size scales with betweenness and color indicates module membership; gold squares mark the six candidates. Only DELLA (M_28308), ATHB-6 (M_36215) and bHLH149 (M_58597) are sequence-specific regulators and enter the dynamical model.

**Figure S10.** WGCNA construction. (a) Scale-free topology fit (*R*²) and mean connectivity as a function of the soft-thresholding power. The conventional criterion of *R*² > 0.8 is not reached at any power; power 4 (dashed line), the highest fit among powers up to 10, was used, giving *R*² = 0.59. The module partition is therefore heuristic: modules are a convenient partition of a correlated expression matrix, not discrete biological units, and the boundaries between them are soft. This is why no conclusion rests on a module boundary, and why the network uses only the highest-kME members of each module as representatives. (b) Gene dendrogram of the 8,000 most variable staged transcripts, with the nine co-expression modules marked by color. (c) Module sizes, with each bar filled using the same WGCNA color label. The colors in (b) and (c) are the module labels used throughout the manuscript (MEturquoise, MEblue, MEbrown, MEyellow, MEgreen, MEred, MEblack, MEpink, MEgrey); MEturquoise, MEblue and MEbrown are the three largest and are the ones carried into the network analyses; MEgrey (172 genes) is the unassigned pool and is not treated as a co-expression module.

**Figure S11.** The minimal Boolean network, drawn on a circle with the modules kept together. The ten nodes retained in the dynamical model are colored by module (blue, female-high; pink, stage-correlated; brown, male-high) and the 20 signed edges retained by the rule-construction procedure are drawn as dashed blue arrows for repression and solid red arrows for activation, with width proportional to the GENIE3 weight (3 activations, 17 repressions). Gold rings mark the three sequence-specific regulators that are clamped in Figure 5.

**Figure S12.** Edge-level stability of the inferred network. (a) Number of the 20 edges of the primary network that each independent refit recovers: the eight further 300-tree networks (green), and the primary seed at nTrees = 100 and 1,000 (gold). (b) For each of the 20 edges, the number of the ten refits that recover it; the dashed line marks recovery by all ten. One edge is recovered by every refit and one by none. The twenty edges are a minority of the 52 distinct edges selected across the ten refits (counted without the primary network), so the network is not identifiable at the edge level even though its attractor structure and the direction of the DELLA effect are preserved.

**Figure S13.** Clamp effects across the network ensemble. (a) Change in the female-like basin, in percentage points, after clamping DELLA ON (blue, to the right) or OFF (red, to the left), for each of the eleven independently inferred networks, ordered by the unclamped basin. Every ON bar is non-negative and every OFF bar non-positive; the two networks with no bar change in neither direction. (b) Number of targets that DELLA regulates in each network. The zero-effect networks are not ones from which DELLA is missing - it regulates two to three targets in each - but ones in which forcing its state leaves the attractor partition unchanged. Exact parameters are given in Table S11.

**Figure S14.** Attractor states of all eleven networks. (a) Every attractor of every network as a ten-bit state (red, ON; blue, OFF) in the node order of Figure 4; networks are ordered by their number of attractors. (b) Basin composition of each network, with attractors grouped by class: in all eleven the largest single basin belongs to the uncommitted class (sand), so the female-like (blue) and male-like (brown) states are minorities throughout. (c) Cumulative coverage of the state space by successively smaller basins; the three largest basins account for 64-100% of the state space in every network, so the additional attractors are peripheral.

**Figure S15.** How the wiring differs between networks. (a) For each of the ten targets (rows) and each of the eleven networks (columns), the number of the primary network’s two regulators that the network also retains: two (dark), one (sand) or none (pale). (b) The two regulators retained by the primary network for each target. Two targets, M_17696 and F_64589, keep both regulators in most networks; ATHB-6 and bHLH149 keep both in none. The complete edge list, with signs and weights, is given in Table S13. (c) The consensus network, formed by taking for each target the two regulators selected most often across the eleven fits; edge width gives the number of networks retaining that regulator (median 7, range 4-11). All twenty consensus edges are repressive.

**Figure S16.** The sample-quality screen behind the reduction from 42 libraries to 36. (a) Mean Spearman correlation of each library with its group mates; the dashed line marks the 0.8 threshold and rings mark M04-1 (0.72) and M04-2 (0.80), which fall at or below it. (b) Male-minus-female marker-panel score for every library, with rings on the three F02 replicates, which sit on the male side of zero despite being staged as female. F02 was removed on the panel result and M04 on the correlation result; M04-3 passes both criteria but is excluded because its group can no longer be tested.

**Figure S17.** Coarse-graining sensitivity of the ten-node network. The two construction choices fixed by convention in the main model were varied on the primary GENIE3 fit: the number of regulators retained per target (1, 2 or 3) and whether regulators from the target’s own co-expression module are admissible. Bars give the female-like basin of the resulting network for three conditions: unclamped, DELLA clamped ON and DELLA clamped OFF, the last two implemented by replacing the DELLA update rule with a constant. With the cross-module restriction held (left), the DELLA-ON basin stays at or above the unclamped value and DELLA-OFF at or below it at every k - equal to all three at k = 1, where DELLA has no downstream edge - so the direction of the gate does not depend on how coarsely each node is described. Admitting same-module regulators (right) inverts the OFF response, which is why the restriction is stated as a structural assumption rather than an empirical result. The k = 2, cross-module-only case reproduces the published network exactly.

**Table S1.** Betweenness of the six bottleneck candidates under four graph conventions: directed and weighted (the convention used in Table 1), directed unweighted, undirected weighted, and undirected unweighted. One row per candidate, giving its module, the two betweenness values compared in Figure S1, the graph version, the number of edges, the weight definition, the normalization, the four convention-specific values, the rank under each ranking convention, and the degree-matched null mean and z score.

**Table S2.** Logic sweep of the primary network: the 1,024 realizations obtained by replacing each node’s operator with its dual. One row per realization, giving the combination index, the number of nodes wired as OR, the attractor count, and the female-like basin under the inferred logic, with DELLA clamped ON and with it clamped OFF, each with the Hamming distance from that attractor to the reference female state. Provided as a CSV.

**Table S3.** Asynchronous residence times: 30 runs of 10,000 single-node flips from random initial states. One row per run, giving the number of steps, the time spent in each basin, the number of transitions, the mean residence time per basin, and the fraction of time in each.

**Table S4.** Node bootstrap: 500 networks rebuilt with randomly drawn module hubs. One row per network, giving the hub set, the attractor count, the female-like basin unclamped and with DELLA clamped ON, whether clamping produced a perfect single-attractor lock, and whether it was monotonic. Provided as a CSV.

**Table S5.** Multi-knockout: every single, double and triple deletion among the three regulators, with orphaned targets rewired to their next-best regulator. One row per knockout set, giving the set deleted, the number of nodes dropped, the attractor count, the three basin sizes, the female basin with DELLA clamped ON, and the change in female basin relative to the complete network.

**Table S6.** DESeq2 and limma-voom calls for the stage-1 contrast. One row per transcript, giving its significance and log2 fold change under each pipeline and a class label (both, DESeq2 only, limma only, neither). Provided as a CSV.

**Table S7.** Mfuzz cluster divergence timeline: for each cluster of each sex series, the number of member genes, the female-minus-male centroid gap at every shared stage, the gap at stage 1, the maximum gap, and the stage at which divergence begins.

**Table S8.** Module enrichment of the conversion-responsive transcripts: module size, number of responsive transcripts, expected number, fold enrichment, hypergeometric P and FDR, and the mean absolute effect size of the module’s members in the conversion contrast.

**Table S9.** Assembly completeness and alignment. (a) BUSCO assessment of the two de-redundified libraries (v3.0.2, embryophyta_odb9, 1,440 orthologues, transcriptome mode): counts and percentages of complete, single-copy, duplicated, fragmented and missing orthologues. (b) Alignment of the 42 Illumina libraries to the merged 57,740-transcript reference: total reads, uniquely mapped, multiple-locus, too-many-loci and total mapped percentages.

**Table S10.** Effect sizes of the three regulators and four late-female markers in the spontaneously sex-converted flowers, with 95% confidence intervals, FDR and module assignment.

**Table S11.** The eleven independently inferred networks. For each: seed, nTrees, number of attractors, female-like basin without clamping and after clamping DELLA ON or OFF, the resulting changes, and the number of targets DELLA regulates. The primary model was produced by the full pipeline at seed 20261028; because the random-number state consumed by earlier steps differs, refitting with that same seed yields a different forest, and both rows are listed.

**Table S12.** Attractors of all eleven independently inferred networks. Each row gives one attractor: its ten-bit state in node order, whether it is a fixed point or a cycle, the number of states in its basin, the basin as a percentage of the 1,024-state space, and its score on the femaleness axis. Within each network the attractor with the highest score is labeled female-like and the one with the lowest male-like; any attractor between them is labeled other.

**Table S13.** Rules of all eleven independently inferred networks: one row per target and network, giving the two regulators retained, their correlation signs and their GENIE3 weights. With Tables S11 and S12 this specifies every network in the ensemble completely.

**Table S14.** Logic sweep and asynchronous update across the eleven networks. Each network was evaluated under all 1,024 operator realizations, with DELLA clamped ON and with it clamped OFF; attractors were classified on the femaleness axis, as elsewhere. The async columns give the female-like basin under random asynchronous updating (30 runs of 10,000 single-node flips, the same protocol as Table S3), as the median and the range across runs. Note that ON basin 100 counts the realizations in which the female-like basin occupies the whole state space, a weaker criterion than the perfect single-attractor lock reported in the Results, which further requires a single attractor at Hamming distance zero from the reference state: for the primary network the former is met in 512 realizations and the latter in 256.

**Table S15.** Coarse-graining sensitivity of the ten-node Boolean network. Rows vary the number of regulators retained per target and the admissibility of same-module regulators on the primary GENIE3 fit. Basin fractions are percentages of the 1,024-state space; the last two columns give the female-like basin after the DELLA update rule is replaced by a constant, following the convention of Table S11. The k = 2, cross-module-only row reproduces the published values (28.1%, 15.6%, 100%, 18.8%). Direction is preserved across k under the cross-module restriction and inverted for DELLA OFF when same-module regulators are admitted.

